# Early post-fire detections and site use of medium- to large-sized mammals across burn-severity classes after the 2025 Gyeongbuk megafire, South Korea

**DOI:** 10.64898/2026.12.10.773093

**Authors:** Jinhwi Kim, Donggul Woo

**Author notes:** **Correspondence:** Donggul Woo, Mammal Restoration Team, Research Center for Endangered Species, National Institute of Ecology, Yeongyang, Gyeongbuk Province 36531, Republic of Korea.

## Abstract

Mammal use of recently burned forests remains poorly documented in South Korea. We examined detections and estimated site use of medium- to large-sized mammals across unburned, surface-stem fire, and crown-fire forests during the first 13 months following the 2025 Gyeongbuk megafire. Camera-trap surveys at 19 stations yielded 3,017 independent detection events from ten species over 5,381 camera-days. Eight of ten species were detected in burned forests during the first month of monitoring. Overall photographic encounter rates were highest in crown-fire areas, although patterns varied among species. The community-level count model showed no clear associations with the measured environmental variables. In contrast, a multi-species occupancy model indicated higher estimated site use in crown-fire areas than in unburned areas and at higher topographic positions, and lower site use in mixed forests than in coniferous forests. Associations with vegetation indices were generally uncertain, and species-specific associations between detection rates and vegetation greenness weakened after accounting for seasonality. These findings highlight the importance of assessing wildlife use before post-fire interventions and considering the retention of remaining forest structures and natural regeneration alongside active restoration. Continued monitoring could help assess mammal responses to subsequent management and forest development.

## 1. Introduction

Wildfire can rapidly change forest structure and the distribution of resources used by wildlife. Changes in vegetation cover, shelter, and the availability of forage and prey may alter where mammals move and feed (Albery et al., 2021; Banks et al., 2011; Plumanns-Pouton et al., 2025). Extreme fire activity is also increasing in several regions, even though trends in total burned area differ globally (Cunningham et al., 2024; Kelley et al., 2025). Understanding mammal responses to these disturbances is therefore important for assessing the ecological condition of recently burned forests.

Mammal responses to fire vary with species ecology, burn severity, and landscape context (Forney and Peacock, 2024; Geary et al., 2020). Some species decline or become less frequently recorded after fire (Magioli et al., 2024), whereas others continue to use burned habitats, potentially benefiting from altered vegetation or food availability (Calhoun et al., 2023; Cheon et al., 2024; Forney and Peacock, 2024; Miritis et al., 2024). These contrasting responses highlight the importance of examining both spatial differences in burn severity and temporal changes in post-fire habitat conditions (Magioli et al., 2024).

South Korea has experienced several large forest fires over recent decades (Jo et al., 2023). The 2025 Gyeongbuk megafire affected nearly 100,000 ha, and we examined mammal activity in the affected landscape shortly after fire suppression. Previous Korean studies have addressed vegetation recovery, post-fire management, and longer-term mammal responses (Lee et al., 2010; National Institute of Forest Science, 2007, 2016; Lee and Rhim, 2012), but early patterns of medium- to large-sized mammal detections across burn conditions remain poorly documented. The affected region also supports nationally designated endangered mammals (*Wildlife Protection and Management Act*, 2022), including long-tailed goral (*Naemorhedus caudatus*), leopard cat (*Prionailurus bengalensis*), and yellow-throated marten (*Martes flavigula*). Information on their use of recently burned forest is relevant to post-fire conservation assessments.

We conducted a 13-month camera-trap survey beginning shortly after the 2025 Gyeongbuk megafire. We aimed to (1) describe detections and detection-adjusted site use across unburned, surface-stem fire, and crown-fire areas; (2) examine temporal variation during the early post-fire period; and (3) assess associations with vegetation indices, forest type, and topography. We expected several mammal species to use fire-affected forests, including severely burned stands, rather than avoid them uniformly. We also expected that changes in vegetation greenness and moisture would help explain species-specific patterns of detections and site use, particularly for forest-associated mammals.

## 2. Materials and Methods

### 2.1 Study area

The 2025 Gyeongbuk megafire burned approximately 99,446 ha (994.46 km²) across seven administrative regions of South Korea between 22 and 28 March 2025 (Korea Forest Service, 2026). We surveyed forests in Yeongyang, Yeongdeok, and Cheongsong, where unburned, surface-stem, and crown-fire areas occurred within the study landscape.

Field assessment began on 1 April 2025, shortly after fire suppression, initially without satellite-derived burn-severity information. We subsequently used a preliminary burn-severity map based on the differenced Normalized Burn Ratio (ΔNBR), derived from Landsat 8 OLI/TIRS imagery acquired before and after the fire (11 March 2025 and 5 April 2025; U.S. Geological Survey, 2025), following the classification thresholds of Lutes et al. (2006). The map guided further field assessments and camera placement, while burn severity at camera sites was classified based on canopy consumption, stem charring, and surface fuel combustion. Sites were categorized as unburned (intact canopy and ground vegetation), surface-stem fire (burned surface fuels and charred stems, with foliage remaining), or crown fire (extensive canopy consumption and upper-stem charring; **Fig. 1A–C**).

**Fig. 1.**
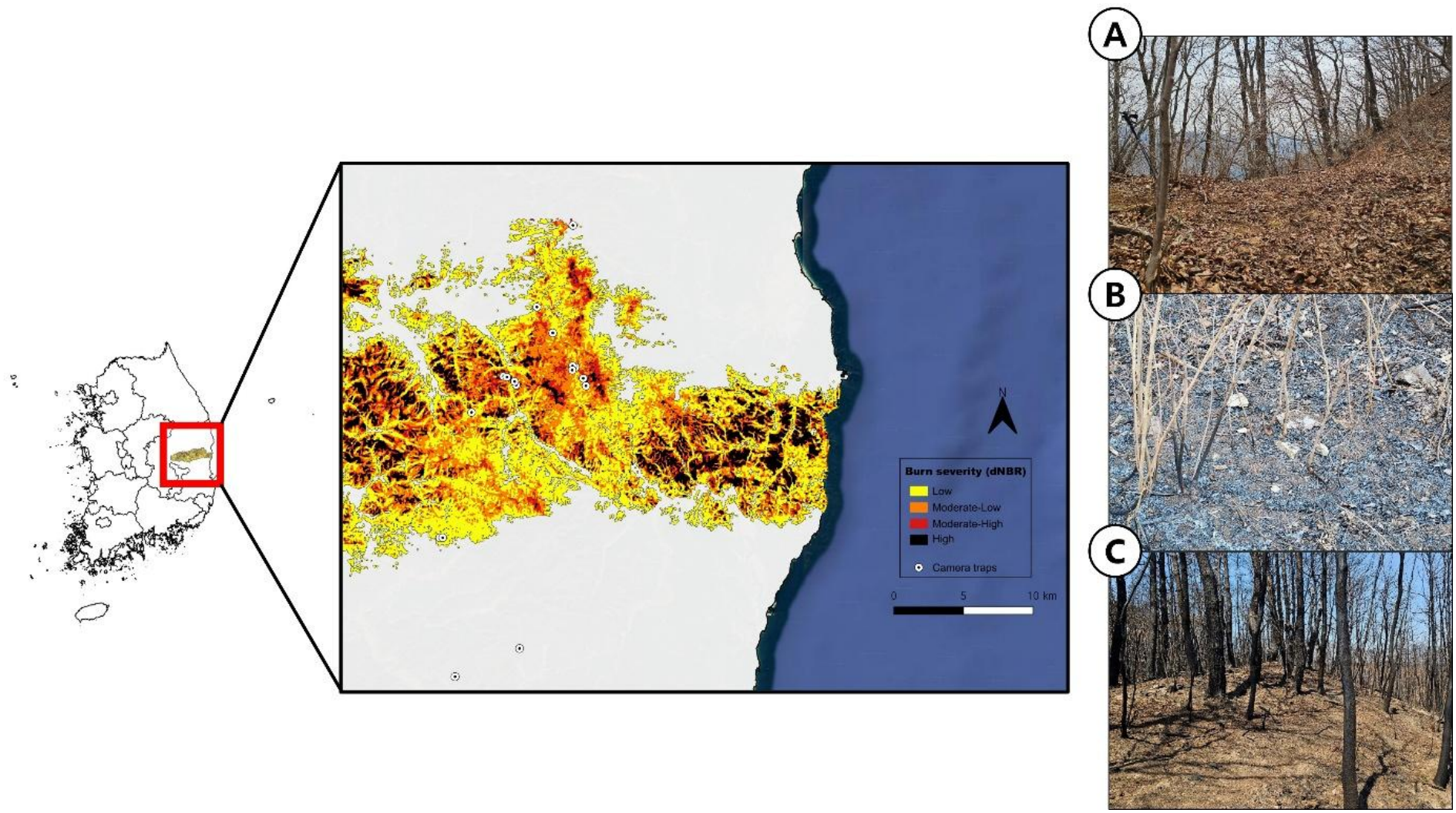
Study area and camera-trap locations following the 2025 Gyeongbuk megafire, South Korea. Representative photographs show the three field-assessed burn-severity classes: (A) unburned, (B) surface-stem fire, and (C) crown fire. Satellite-derived burn severity was mapped using the differenced Normalized Burn Ratio (ΔNBR) calculated from Landsat 8 imagery acquired on 11 March and 5 April 2025 (U.S. Geological Survey). The inset shows the location of the study area in South Korea. Basemap imagery was obtained from Google Satellite and visualized using QGIS.

### 2.2 Data collection

Because access to the fire-affected areas was restricted, we opportunistically deployed 22 motion-triggered cameras (Reconyx HyperFire 2) along accessible animal paths. Monitoring extended from April 2025 to April 2026. Cameras were positioned 70–80 cm above the ground and took three photographs per trigger at 1-s intervals.

We reconstructed camera operating periods from deployment and maintenance records and photographic timestamps to account for equipment failures and interruptions (Jayasekara et al., 2022; Silva-Rodríguez et al., 2025). Where a failure occurred before the next inspection, the last photograph was used to estimate the end of operation. We calculated active camera-days for each station and month, counting overlapping deployment dates only once.

Nineteen stations were retained after excluding cameras with fewer than 90 operating days or incomplete records: two unburned stations (657 camera-days), six surface-stem fire stations (2,082 camera-days), and eleven crown-fire stations (2,642 camera-days).

### 2.3 Environmental data acquisition

We used Sentinel-2 Level-2A imagery obtained from the Copernicus Data Space Ecosystem to describe vegetation greenness, moisture, and surface water conditions. We selected a pre-fire reference image from 9 March 2025 and 13 monthly post-fire images from April 2025 to April 2026, each with scene-level cloud cover below 20%. Using QGIS (v3.40.14), we calculated the Normalized Difference Vegetation Index [NDVI = (NIR − Red)/(NIR + Red)], Normalized Difference Moisture Index [NDMI = (NIR − SWIR)/(NIR + SWIR)], and Normalized Difference Water Index [NDWI = (Green − NIR)/(Green + NIR)] (Bilal, 2025; Hislop et al., 2018; Ibarra-Bonilla et al., 2024). Monthly values were extracted at each camera station, and changes in spectral indices (ΔNDVI, ΔNDMI, and ΔNDWI) were calculated by subtracting the pre-fire reference values from the corresponding monthly post-fire values.

Forest type (coniferous, deciduous, or mixed) was obtained from the 1:5,000 forest map of the Korea Forest Service. Elevation and slope were derived from a 90-m resolution digital elevation model (National Geographic Information Institute, 2024). Topographic position index (TPI) was calculated as the difference between each cell’s elevation and the mean elevation of its eight surrounding cells (3 × 3-cell moving window).

### 2.4 Data preparation

We identified ten native mammal species from the photographic records after excluding false triggers, domestic animals, and small rodents: long-tailed goral (*Naemorhedus caudatus*), leopard cat (*Prionailurus bengalensis*), yellow-throated marten (*Martes flavigula*), roe deer (*Capreolus pygargus*), water deer (*Hydropotes inermis*), wild boar (*Sus scrofa*), Asian badger (*Meles leucurus*), raccoon dog (*Nyctereutes procyonoides*), Korean hare (*Lepus coreanus*), and Siberian weasel (*Mustela sibirica*).

Photographs of the same species at the same camera station within 30 min of the first photograph of each event were treated as one independent detection event. Different species were counted separately.

For count-based analyses, detection events were aggregated by species, camera station, and month. Species not detected during an operating station-month were assigned zero counts, whereas station-months without camera operation were excluded. The resulting dataset comprised 209 station-months and 2,090 species–station–month observations. We described detection-based assemblage composition within each burn-severity class using observed species richness (S), Shannon diversity (H′ = −Σpᵢ ln pᵢ), and Pielou’s evenness (J′ = H′/ln S), where pᵢ denotes the proportion of independent detection events attributed to species i (Pielou, 1966; Shannon, 1948).

For occupancy modelling, each month was divided into three detection occasions (days 1–10, 11–20, and 21 to the end of the month). For each species, occasions were coded as detected (1) or not detected (0) when cameras were operating, whereas occasions without camera operation were treated as missing rather than non-detections (MacKenzie et al., 2002). The number of active camera-days per occasion was retained to model detection probability.

### 2.5 Statistical analysis

We calculated relative abundance indices (RAI) as independent detection events per 100 camera-days for each species and burn-severity class, both monthly and over the entire monitoring period (Lu et al., 2025; Tanwar et al., 2021). We included active stations with zero detections in the calculation and used RAI as a measure of photographic encounter rates rather than population abundance.

To examine associations between mammal detection rates and environmental characteristics, we used a negative-binomial mixed model including burn severity, forest type, slope, TPI, ΔNDVI, ΔNDMI, and ΔNDWI as predictors, with species and camera station as random intercepts. We further examined species-specific associations with ΔNDVI for four forest-associated herbivores (Korean hare, long-tailed goral, roe deer, and water deer; Kim et al., 2025; Lee and Rhim, 2012; Yoon et al., 2026), an umbrella species (yellow-throated marten; Choi et al., 2015; Kang et al., 2024), and an ecosystem engineer (wild boar; Lee and Lee, 2019). For these species, we fitted separate zero-inflated negative-binomial models with camera station as a random intercept. Both types of count models used a log link and accounted for differences in sampling effort by including the log-transformed number of active camera-days as an offset.

To account for imperfect detection in camera-trap surveys, we used a multi-species, multi-season occupancy model with the same environmental predictors as in the community-level count model, allowing associations to vary among species. Detection probability was modeled in relation to camera operating effort [log(camera-days/10)], and temporal dependence was accounted for using species-specific first-order autoregressive effects. Given the mobility of the study species, we interpreted monthly occupancy probabilities as site-use probabilities. We averaged these probabilities across stations within each burn-severity class and across months to describe overall site use. Continuous environmental predictors were standardized, with unburned areas and coniferous forests as reference categories where applicable.

We repeated the analyses using burned stations only to examine the influence of the unburned reference sites, retaining the original predictor standardization. Because vegetation and mammal activity vary seasonally, we included annual sine and cosine terms in additional community-level count and occupancy models and species-specific count models for roe deer, wild boar, Korean hare, and yellow-throated marten. We also examined Pearson correlations among vegetation indices across active station-months and repeated the community-level count analysis without ΔNDMI and ΔNDWI to assess the influence of correlated predictors on the estimated association with ΔNDVI.

We fitted the models using a Bayesian approach via the brms (Bürkner, 2017) and the tMsPGOcc function in spOccupancy (v0.8.2; Doser et al., 2022). Model convergence was assessed using rank-normalized R-hat values and bulk and tail effective sample sizes (Vehtari et al., 2021), together with divergent-transition diagnostics for the count models. Model fit for the occupancy models was assessed using posterior predictive checks with the Freeman–Tukey statistic, grouping observations by camera station. Posterior means and the 2.5% and 97.5% quantiles were used as estimates and the limits of the 95% credible intervals (CrIs), respectively. All analyses were performed in R (v4.5.1). Detailed model specifications and fitting settings are provided in the accompanying R code.

## 3. Results

### 3.1. Community-level and species-level detection patterns

Over the 13-month monitoring period, we recorded 3,017 independent detection events from ten mammal species across 19 camera stations, with a total sampling effort of 5,381 camera-days. Of these, 214 events were recorded in unburned areas, 864 in surface-stem fire areas, and 1,939 in crown-fire areas. Overall RAI was highest in crown-fire areas (73.4 detections per 100 camera-days), followed by surface-stem fire (41.5) and unburned areas (32.6). Observed species richness was similar across burn-severity classes (9–10 species), with Shannon diversity ranging from 1.7 to 1.8 and Pielou’s evenness from 0.7 to 0.8.

Species-specific RAI varied across burn-severity classes (**Fig. 2A**). Water deer, Asian badger, raccoon dog, leopard cat, and Korean hare showed their highest RAI in crown-fire areas, whereas roe deer and wild boar had their highest RAI in surface-stem fire areas. Yellow-throated marten had its highest RAI in unburned areas. Long-tailed goral and Siberian weasel were infrequently detected, with 13 and 32 independent events, respectively.

**Fig. 2.**
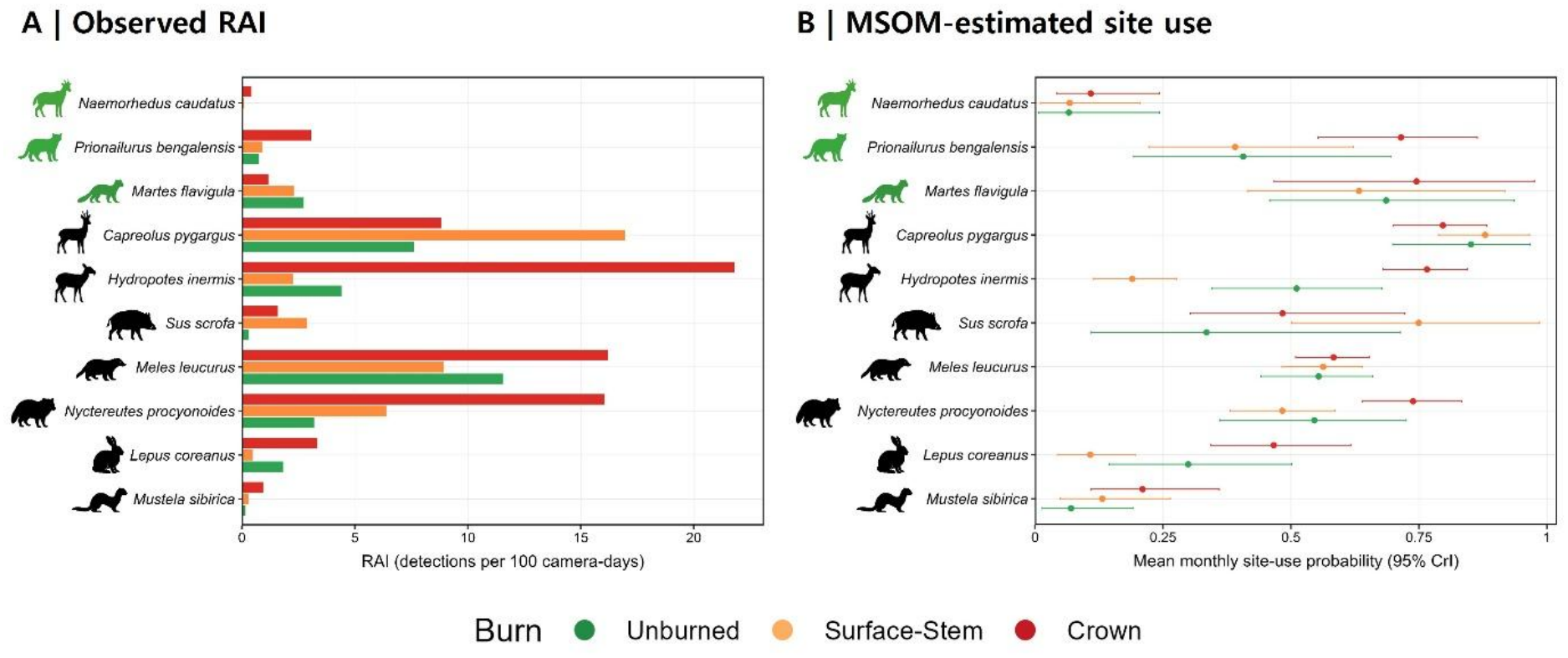
Photographic encounter rates and estimated site-use probabilities of medium- to large-sized mammals across burn-severity classes. (A) Relative abundance index (RAI), expressed as independent detection events per 100 active camera-days. (B) Mean monthly site-use probabilities estimated from the multi-species occupancy model (MSOM), averaged across camera stations within each burn-severity class and across the 13-month monitoring period (April 2025–April 2026). Points and horizontal bars in panel B represent posterior means and 95% credible intervals, respectively. Colors indicate unburned (green), surface-stem fire (orange), and crown fire (red).

Estimated site-use probabilities showed some differences from the observed RAI patterns (**Fig. 2B**). Roe deer had relatively high estimated monthly site-use probabilities across burn-severity classes. Leopard cat, water deer, and raccoon dog generally had higher estimated site-use probabilities in crown-fire areas, whereas long-tailed goral and Siberian weasel had low probabilities across burn-severity classes. However, 95% credible intervals (CrIs) overlapped among burn-severity classes for several species.

### 3.2. Temporal variation in detection rates and site use

Several mammal species were detected in both surface-stem fire and crown-fire areas during the first month of monitoring (April 2025; **Fig. 3A**). Water deer showed pronounced increases in RAI in crown-fire areas during winter, while roe deer exhibited substantial monthly fluctuations, particularly in surface-stem fire areas. Leopard cat generally maintained higher detection rates in crown-fire areas than in the other burn classes. Long-tailed goral and Siberian weasel were detected sporadically. Asian badger detections declined toward winter, with no detections from December to February.

**Fig. 3.**
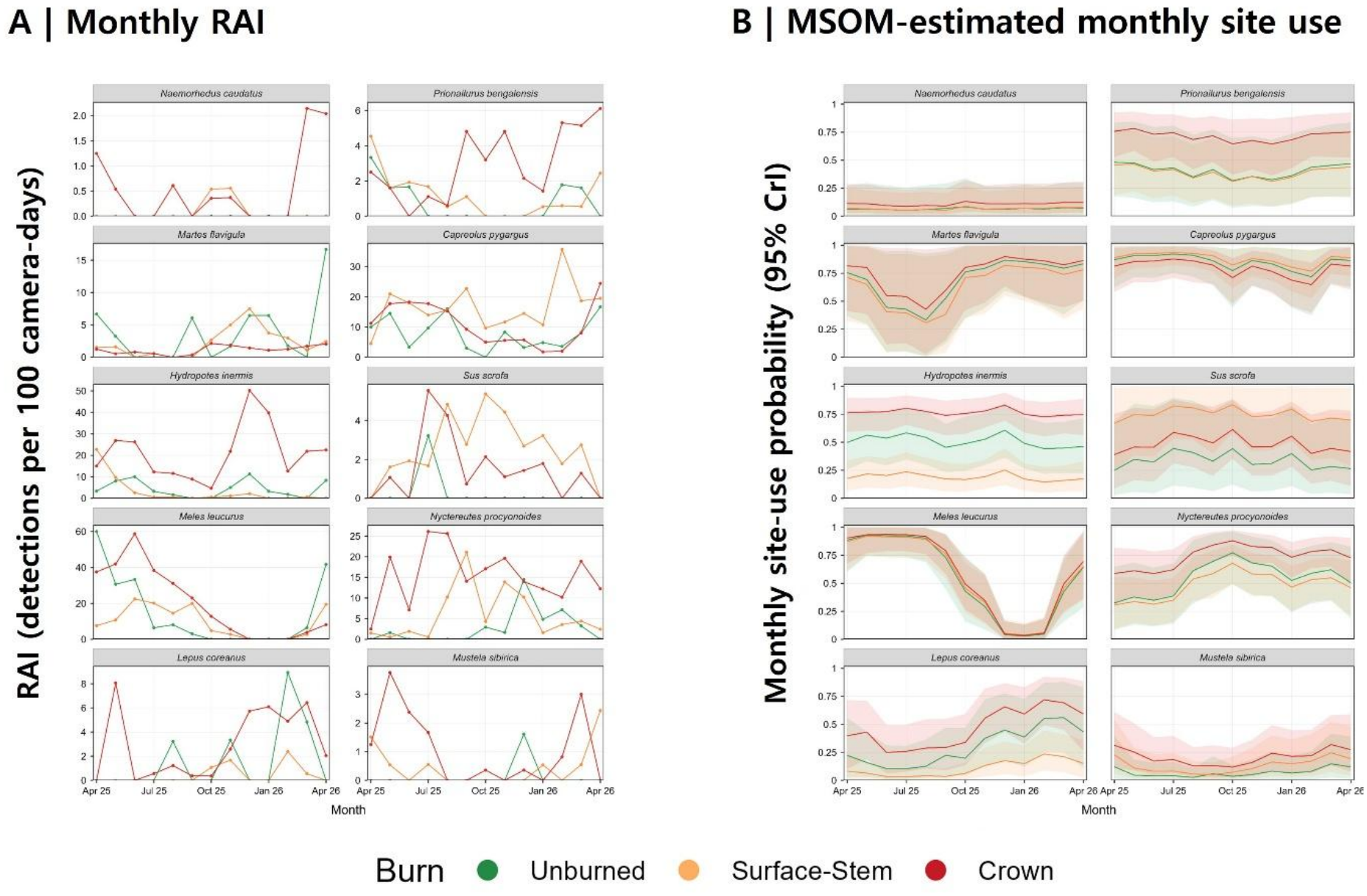
Monthly variation in mammal encounter rates and estimated site-use probabilities across burn-severity classes. (A) Monthly relative abundance index (RAI), expressed as independent detection events per 100 active camera-days. (B) Monthly site-use probabilities estimated from the multi-species occupancy model (MSOM). Solid lines and shaded ribbons in panel B represent posterior means and 95% credible intervals, respectively. Colors indicate unburned (green), surface-stem fire (orange), and crown fire (red). Monitoring extended from April 2025 to April 2026.

Estimated monthly site-use probabilities changed relatively gradually for most species (**Fig. 3B**). Roe deer maintained relatively high probabilities throughout the monitoring period, whereas yellow-throated marten showed a decline during early summer followed by an increase toward autumn. Korean hare showed an overall increase in estimated site use over the monitoring period.

### 3.3 Environmental and topographic predictors

Convergence diagnostics indicated satisfactory mixing for the examined parameters in the primary and burned-only models. One divergent transition occurred in the burned-only count model for long-tailed goral. Posterior predictive checks of the occupancy models indicated no pronounced lack of fit at the community level, although discrepancies occurred for some species during individual months. Monthly changes in spectral indices showed different seasonal patterns (**Fig. A.1**). Relative to the pre-fire reference, ΔNDVI increased during the growing season before declining toward winter, while mean ΔNDMI across all stations remained negative throughout the monitoring period. In contrast, ΔNDWI shifted from predominantly negative values to positive values during winter. Across burn-severity classes, ΔNDVI was generally higher in unburned areas, ΔNDMI was less negative in surface-stem fire areas, and ΔNDWI was relatively higher in crown-fire areas.

The community-level negative-binomial count model showed no clear associations between detection-event rates and the measured environmental variables (**Fig. 4A**). In contrast, the multi-species occupancy model indicated higher estimated site use in crown-fire areas than in unburned areas and at higher topographic positions, and lower site use in mixed forests than in coniferous forests (**Fig. 4B**). Associations with the remaining environmental predictors were uncertain. In the burned-only occupancy analysis, estimated site use was higher in crown-fire than in surface-stem fire areas, and the positive association with topographic position persisted, whereas the association with mixed forest was uncertain.

**Fig. 4.**
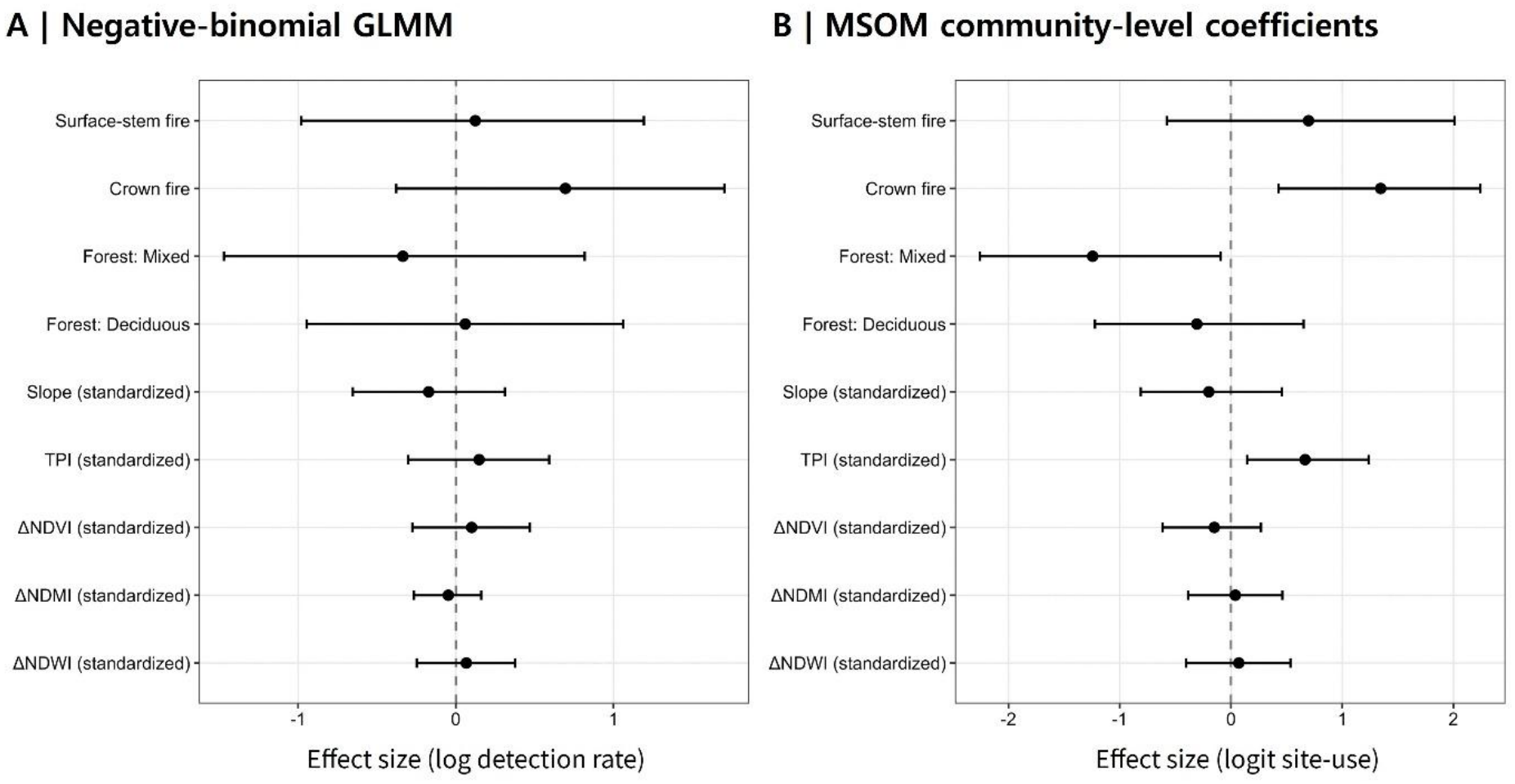
Community-level environmental associations with mammal detection rates and site-use probabilities. (A) Regression coefficients from the Bayesian negative-binomial generalized linear mixed model on the log scale of expected detection-event rates. (B) Community-level coefficients from the multi-species occupancy model (MSOM) on the logit scale of site-use probabilities. Points and horizontal bars represent posterior means and 95% credible intervals, respectively. Dashed vertical lines indicate zero. Reference categories are unburned sites and coniferous forests. Continuous predictors were standardized. TPI denotes topographic position index; ΔNDVI, ΔNDMI, and ΔNDWI denote changes in the normalized difference vegetation, moisture, and water indices, respectively, relative to the pre-fire reference.

Species-specific zero-inflated negative-binomial models showed contrasting associations with ΔNDVI (**Fig. A.2A**). Estimated detection-event rates in the count component were positively associated with ΔNDVI for wild boar and negatively associated with ΔNDVI for Korean hare and yellow-throated marten. Associations for the remaining species were uncertain. Similar patterns were observed in the burned-only analyses, although the credible interval for wild boar included zero. Species-specific associations between ΔNDVI and estimated site use were uncertain for all six focal species (**Fig. A.2B).**

The community-level associations with crown fire, forest type, TPI, and ΔNDVI remained similar after seasonal adjustment. ΔNDVI and ΔNDWI were negatively correlated (r = −0.72), but the community-level association between ΔNDVI and detection-event rates remained uncertain after excluding ΔNDMI and ΔNDWI. Species-specific associations with ΔNDVI weakened after seasonal adjustment, with all four corresponding 95% CrIs including zero.

## 4. Discussion

### 4.1. Mammal use of recently burned forests

As expected, several mammal species were detected in burned forests during the first month of monitoring following the 2025 Gyeongbuk megafire. These observations complement previous studies in South Korea that mainly examined longer-term ecological changes and mammal responses under different post-fire management regimes (Lee and Rhim, 2012; National Institute of Forest Science, 2016).

Similar early post-fire habitat use was reported by Kreling et al. (2021), who found that black-tailed deer returned to their pre-fire home ranges within hours of a megafire despite substantial vegetation loss. However, the deer subsequently expanded their home ranges and increased daily movement, while females in burned areas showed declining body condition. In a follow-up study at the same site, Calhoun et al. (2024) found that home-range sizes returned to levels comparable to pre-fire conditions one year later. These findings illustrate that animals may use burned habitats while experiencing adverse consequences of fire, and that their responses may change over time. As we had no pre-fire mammal observations, we could not determine whether habitat use changed following the fire. The observed use of severely burned forests does not necessarily indicate habitat preference or predict longer-term habitat use.

### 4.2. Species-specific variation in post-fire site use

The contrasting patterns observed among herbivores suggest that their use of burned forests may depend on more than the extent of vegetation damage. Vegetation developing after fire may provide new foraging opportunities, consistent with the fire-magnet effect reported in other fire-affected ecosystems (Allred et al., 2011; Westlake et al., 2020). However, greater vegetation greenness did not consistently correspond to higher encounter rates among herbivores. The forage maturation hypothesis proposes that herbivores balance forage quantity and nutritional quality as plants develop (Hebblewhite et al., 2008). Differences in forage requirements and the timing of vegetation development may therefore contribute to the contrasting patterns among herbivores, although we did not directly measure forage characteristics or feeding behavior.

Food availability and vegetation structure may also influence the use of burned forests by omnivorous and carnivorous mammals. The varied diet of raccoon dogs documented in South Korea (Woo et al., 2022) suggests that opportunistic feeding could allow them to exploit different food resources in disturbed forests. For leopard cats, the loss of vegetation cover may influence hunting opportunities by altering both prey availability and vulnerability (Doherty et al., 2022; Geary et al., 2020). These mechanisms may partly explain their relatively high estimated site use in crown-fire areas.

Vegetation cover has been identified as an important predictor of yellow-throated marten occurrence in South Korea (Kang et al., 2024). However, vegetation cover and temporal changes in vegetation greenness represent different habitat characteristics. The weaker association between marten detections and ΔNDVI after seasonal adjustment suggests that seasonal variation may partly account for the observed negative relationship. The absence of Asian badger detections during winter was consistent with the species’ winter hibernation behavior (Ko et al., 2025), illustrating the importance of considering natural seasonal activity when interpreting post-fire detection patterns.

### 4.3. Environmental associations with mammal detections and site use

Although we expected changes in vegetation greenness and moisture to help explain mammal detections and site use, associations with vegetation indices were generally uncertain. Burn severity and forest type showed clearer associations with estimated site use than with detection-event rates. These two measures represent different aspects of mammal activity and need not show the same environmental associations. Previous studies have also reported variation in mammal responses to wildfire according to burn severity and forest type (Magioli et al., 2024; Miritis et al., 2024).

The positive associations with crown-fire areas and topographic position persisted when unburned stations were excluded, whereas the association with mixed forests became less certain. Broad habitat classifications do not necessarily capture local differences in vegetation structure and remaining cover, and estimated habitat associations depend partly on the spatial scale of environmental measurements (Niedballa et al., 2015). For example, topographic position may influence mammal movement across local terrain, although camera placement along animal paths can also influence detections and estimated habitat associations (Greco et al., 2025). Given the opportunistic camera placement and uneven sampling among burn-severity classes, estimated associations may also reflect local differences among camera locations.

Although NDVI is widely used to examine vegetation dynamics, it does not directly represent forage quality, shelter availability, or other habitat characteristics relevant to mammals (Hwang et al., 2023; Pettorelli et al., 2011). Similarly, Kim et al. (2025) found uncertain association between NDVI and the occupancy of roe deer, water deer, and wild boar in forests affected by wind farm development, although associations with canopy heigh differed among species. Because changes in vegetation indices were calculated relative to a single pre-fire reference, their seasonal variation may reflect both vegetation development and fire-related changes. The weaker species-specific associations with ΔNDVI after seasonal adjustment suggest that seasonal variation may partly account for the observed relationships. Differences in habitat requirements among species may also contribute to the limited community-level associations. Nevertheless, uncertainty in our estimates prevents us from distinguishing genuinely weak ecological relationships from those that could not be estimated precisely.

### 4.4. Implications for post-fire forest management

The occurrence of mammals in recently burned forests highlights the importance of considering wildlife use alongside vegetation damage when planning post-fire interventions. Given the limited associations with vegetation indices in our study, early wildlife monitoring can complement vegetation-based assessments. This is particularly relevant to the conservation of nationally protected species, such as yellow-throated marten, leopard cat, and long-tailed goral, which were detected within the fire-affected landscape.

Salvage logging can remove remaining forest structures, including standing dead trees and coarse woody debris, which contribute to habitat heterogeneity and biodiversity (Thorn et al., 2018). Although our study did not examine the effects of salvage logging, the observed use of severely burned forests provides a reason to assess wildlife use before undertaking post-fire interventions. Retaining remaining forest structures and allowing natural regeneration should be considered alongside active restoration, taking into account local habitat conditions and management objectives. Continued wildlife monitoring could help assess how mammals respond to subsequent interventions and forest development.

## Funding information

This study was funded by the Ministry of Climate, Energy and Environment (NIE-C-2026-78).

## CRediT authorship contribution statement

**Jinhwi Kim:** Conceptualization, Methodology, Software, Formal analysis, Investigation, Data curation, Writing - original draft, Writing - review & editing, Visualization. **Donggul Woo:** Conceptualization, Validation, Investigation, Resources, Writing - review & editing, Supervision, Project administration, Funding acquisition.

## Declaration of Competing Interest

The authors declare that they have no known competing financial interests or personal relationships that could have appeared to influence the work reported in this paper.

## Data Availability

The data and R code supporting the findings of this study have been deposited in Mendeley Data (Kim, 2026; reserved DOI: 10.17632/pckm9j4n4k.1).

## Declaration of Generative AI and AI-Assisted Technologies in the Manuscript Preparation Process

During the preparation of this work, the authors used AI-assisted tools for language refinement and formatting. After using these tools, the authors reviewed and edited the manuscript and take full responsibility for its content.

## Acknowledgements

We thank the mammal restoration team at the National Institute of Ecology, particularly Jonghoon Jeon, for assistance with camera-trap installation and post-fire field surveys.

## Appendix A. Supplementary environmental analyses

**Fig. A.1.**
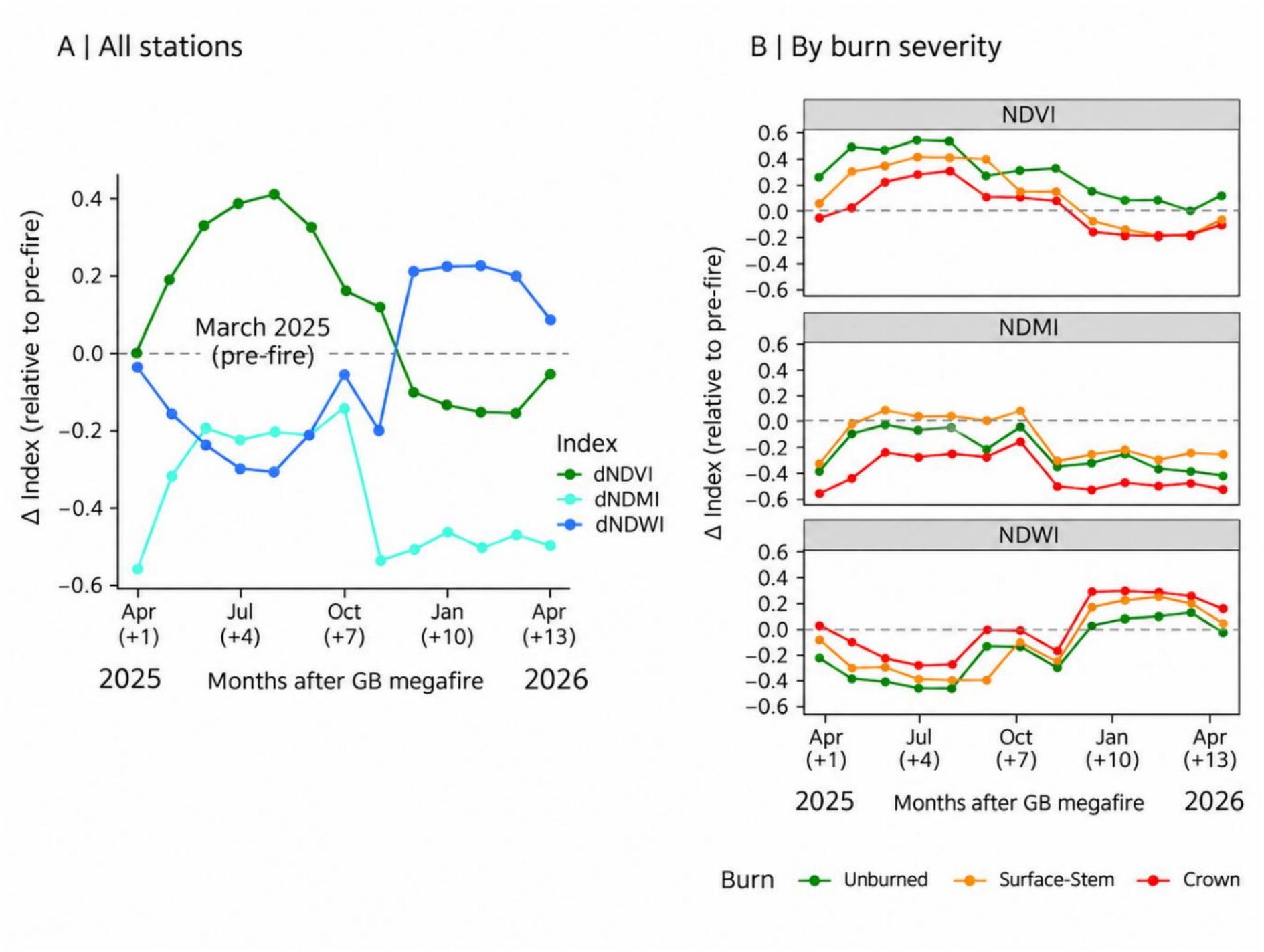
Monthly changes in spectral indices following the 2025 Gyeongbuk megafire. (A) Changes in the normalized difference vegetation index (ΔNDVI; green), normalized difference moisture index (ΔNDMI; light cyan), and normalized difference water index (ΔNDWI; blue), averaged across all camera-trap stations. (B) Changes in each index by burn-severity class: unburned (green), surface-stem fire (orange), and crown fire (red). Values represent changes relative to the pre-fire reference of 9 March 2025. Dashed horizontal lines indicate zero change.

**Fig. A.2.**
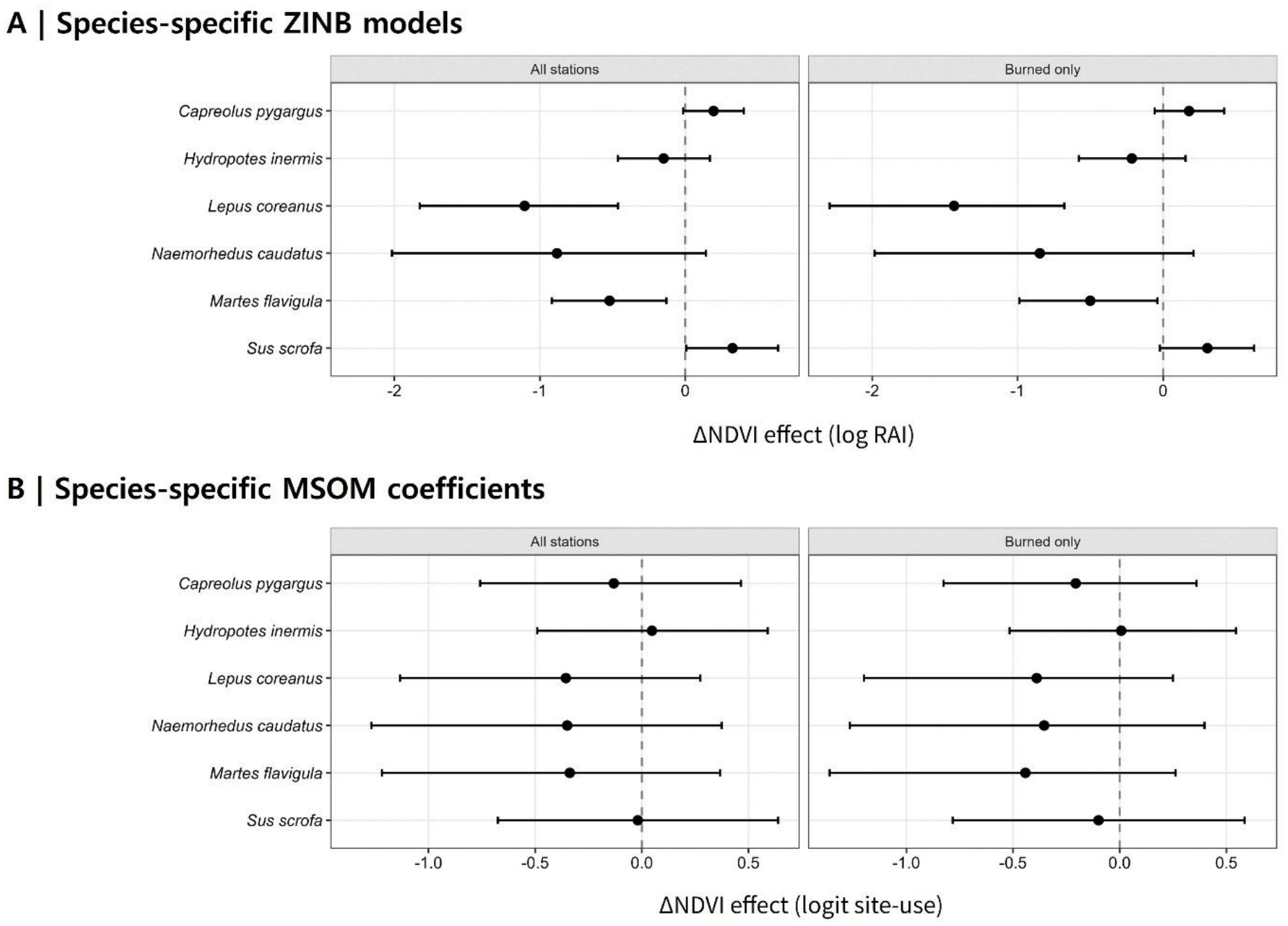
Species-specific associations between vegetation greenness and mammal detection rates and site use. ΔNDVI coefficients from (A) Bayesian zero-inflated negative-binomial (ZINB) models for six focal species on the log scale of the conditional detection-event rates and (B) the multi-species occupancy model (MSOM) on the logit scale of site-use probabilities. Estimates are shown for all camera-trap stations and for burned stations only. Points and horizontal bars represent posterior means and 95% credible intervals, respectively. Dashed vertical lines indicate zero. ΔNDVI denotes the change in the normalized difference vegetation index relative to the pre-fire reference and was standardized across the study dataset.

## Notes

### Competing Interest Statement

The authors have declared no competing interest.

